# Pinocchio: A Stateful Agentic System for Long-Horizon Autonomous Scientific Discovery

**DOI:** 10.64898/2026.12.03.770563

**Authors:** Shengxin Hong, Grace Cooper, Ethan Hillis, Inez Oh, Albert M. Lai, Zachary Abrams

## Abstract

**Objective:** We developed Pinocchio, a stateful agent harness for long-horizon autonomous scientific research, to support complex, multistage investigations by preserving research state across model sessions and coordinating iterative scientific workflows.

**Materials and Methods:** Pinocchio integrates an Orchestrator, reusable skills, a persistent Knowledge State, and an autonomous research loop. The Knowledge State stores provenance-linked research objects. Across iterations, the agent updates this state with analyses, artifacts, and critic feedback, which then conditions the next model session. We compared Pinocchio with Claude Code on three benchmarks: PaperBench, BixBench-Verified-50, and HeurekaBench. We also evaluated the analytical rigor of HeurekaBench responses.

**Results:** On PaperBench, Pinocchio increased mean scores from 0.4247 to 0.5638 with Claude Sonnet 4.5 and from 0.7033 to 0.8375 with GLM-5.2. BixBench-Verified-50 accuracy rose from 78.0% to 86.0%. On HeurekaBench, Pinocchio reached 61.1% multiple-choice accuracy versus 55.6% for Claude Code, scored 3.14 versus 3.45 on open-ended correctness and 4.68 versus 2.23 on analytical rigor.

**Discussion:** Similar gains across backbones, concentrated in method implementation and experimental setup, suggest that a persistent research state helps agents coordinate interdependent research procedures. On HeurekaBench, rigor and case analyses showed that Pinocchio’s lower correctness on open-ended questions stemmed mainly from conclusions that remained faithful to the data, and its analyses were statistically more rigorous.

**Conclusion:** Pinocchio organizes long-horizon autonomous research around a persistent, provenance-aware scientific record, shifting agent execution from transcript-centric interaction toward stateful, iterative coordination. This design improved performance on scientific research tasks and provides a practical foundation for long-horizon scientific discovery.

## BACKGROUND AND SIGNIFICANCE

The rapid growth of the biomedical literature has made identifying relevant scientific evidence increasingly challenging ^1^. Systematic reviews are also time-consuming: a study of completed systematic reviews of medical interventions estimated a mean of 67.3 weeks from project initiation to publication ^2^. Approximately 1.5 million papers are currently indexed in PubMed each year ^3^. This growing scale and complexity of the evidence base motivate methods that can automate interconnected components of the scientific research process.

Recent AI scientist systems extend large language models with tools, multi-agent systems, and iterative workflows to perform substantial portions of the research process. The AI Scientist and Agent Laboratory connect literature review, experimental implementation, analysis, and manuscript preparation in computational research ^4,5^. In biomedicine, BioResearcher and Biomni automate multistep computational analyses ^6,7^; Co-Scientist generates and refines biomedical hypotheses ^8^; Virtual Lab coordinates specialized agents for protein design with experimental validation ^9^; Robin and Kosmos conduct extended investigations that combine literature search, data analysis, and iterative scientific reasoning ^10,11^. Collectively, these systems demonstrate that AI agents can participate in multistage research workflows in which intermediate results inform subsequent investigation.

However, long-horizon scientific discovery raises a deeper problem than task decomposition. Zahavy’s position paper argues that LLMs are effective at induction and deduction within existing symbolic or conceptual spaces but lack the abductive “jump” needed to formulate new explanatory hypotheses or interpretive frameworks ^12^. The paper further illustrates scientific discovery as a process in which new ideas emerge through sequences of intermediate findings, hypotheses, contradictions, and revisions ^12^. Therefore, knowledge required later in an investigation may be produced, challenged, and revised along the research trajectory rather than being available at its outset.

For an autonomous research system, this creates a problem of epistemic control over long horizons. Agent-memory and self-correction methods can retain reflections or use external feedback to revise subsequent actions ^13,14^, while Kosmos introduces a structured world model to support extended investigation ^11^. Long-context studies further show that making information available in context does not ensure that models use it reliably ^15^. In addition, scientific research also requires the status and provenance of evolving hypotheses and findings to remain explicit. These requirements are relevant to biomedical informatics, where provenance and reproducibility are central to interpreting computational research outputs ^16^.

Therefore, we introduce Pinocchio, an agent harness for long-horizon scientific research, integrating an Orchestrator, a reusable skill library, a persistent Knowledge State, and an autonomous research loop. The Knowledge State maintains the research record across model sessions, allowing accumulated evidence, criticism, and revision to condition subsequent investigation. Notably, Pinocchio is model-agnostic, supporting seamless switching between underlying language models and allowing users to adopt locally hosted or otherwise institutionally controlled models when required. Such deployments can reduce the need to transmit sensitive research data to third-party model providers and can support institution-specific privacy and security controls. This flexibility is particularly relevant to biomedical research involving electronic protected health information (ePHI) ^17^. It also enables Pinocchio to be adapted across biomedical tasks and scientific domains through reusable skills, tools, and model configurations.

## OBJECTIVE

Our objective is to develop an agent harness for autonomous scientific discovery that supports biomedical researchers in coordinating complex scientific workflows.

We focused on how an autonomous research system can accumulate intermediate findings, track the status of hypotheses and evidence, and incorporate criticism and revision into subsequent investigation. This design enables subsequent iterations to build on accumulated evidence and preserve the evolving scientific record. We sought to determine whether this organization of the research process improves autonomous research performance across underlying language models.

We evaluated Pinocchio against a Claude Code baseline on three benchmarks, using Claude Sonnet 4.5 and GLM-5.2 as backbone models. PaperBench assessed its ability to interpret scientific papers and implement the research procedures they describe, and we examined overall performance, differences across research-workflow categories, and cross-model consistency. BixBench-Verified-50 and HeurekaBench assessed multistep analysis of biological data and open-ended discovery from single-cell data, respectively, and on HeurekaBench we also evaluated the analytical rigor of the responses.

## MATERIALS AND METHODS

### System Overview

Pinocchio is an agent harness for long-horizon scientific research that coordinates iterative investigation through a persistent Knowledge State. Given a research question and an optional dataset, Pinocchio integrates four elements shown in Figure 1: an Orchestrator, a reusable skill library, a persistent Knowledge State, and an autonomous research loop. The Orchestrator manages Knowledge State access, context construction, iteration and session control, and tool configuration. The skill library provides workflow skills for recurring research procedures and scientific skills for domain-specific analytical methods. The Knowledge State stores the evolving scientific record, including hypotheses, findings, linked literature, analysis results, computational/code artifacts, critiques, and unresolved problems. These components separate research control, scientific memory, and model execution.

**Figure 1.**
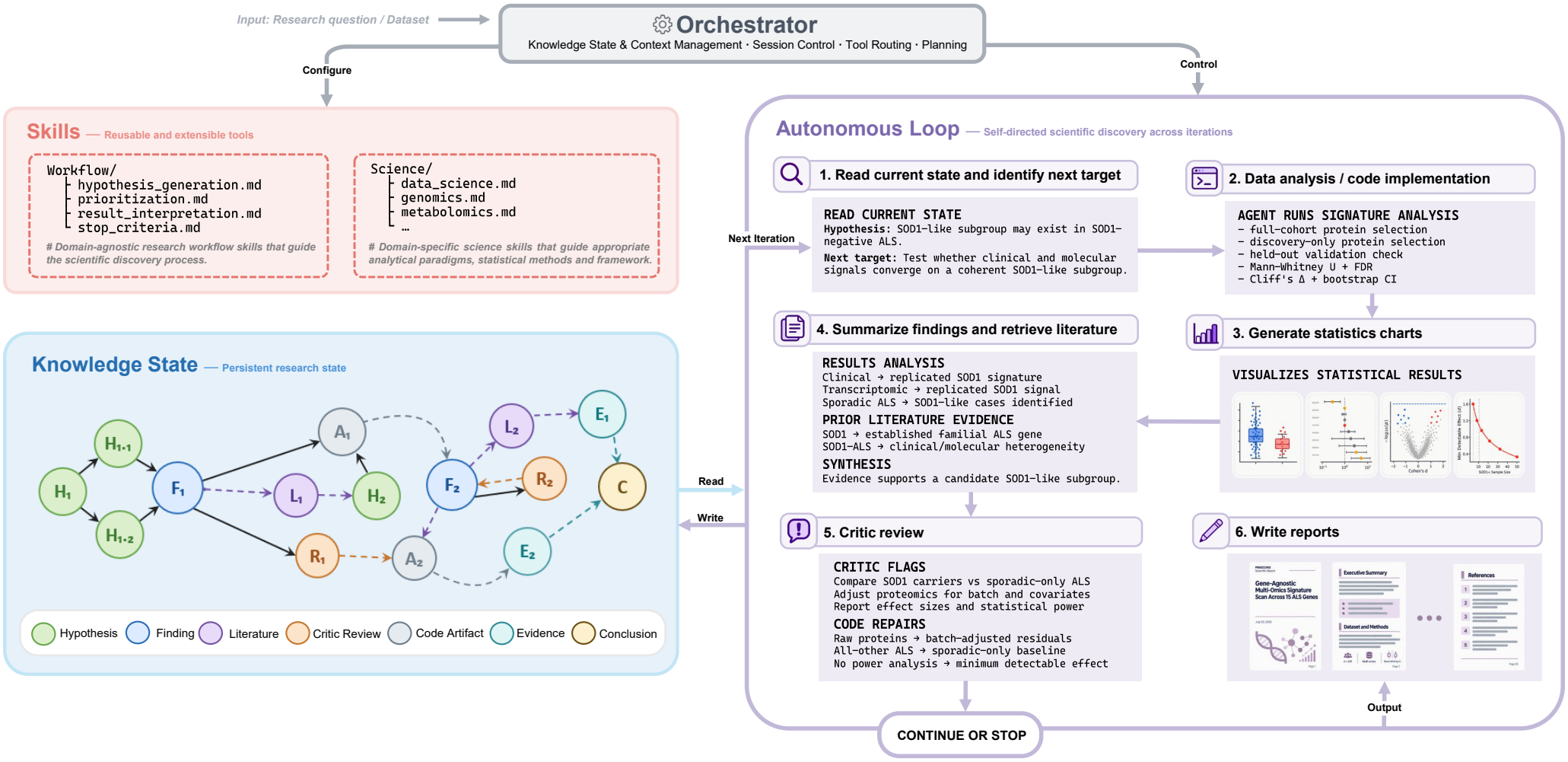
System overview of the Pinocchio architecture and autonomous research loop. **Alt text:** Architecture diagram. An Orchestrator at the top receives the research question and dataset, configures a Skills panel of workflow and domain science skill files, and controls an Autonomous Loop. A Knowledge State panel shows linked hypotheses, findings, literature, critic reviews, code artifacts, evidence, and a conclusion. The loop reads from and writes to this state through six steps: choose the next target, analyze data, generate charts, summarize findings with literature, run a critic review that triggers code repairs, and write reports. An ALS example tests for a SOD1-like subgroup. Each iteration ends by continuing or stopping.

The model transcript serves only as local reasoning and tool-interaction context within an iteration. After each iteration, the model session is reset, whereas the Knowledge State and registered artifacts persist across sessions. Therefore, Pinocchio tracks the evolution of the scientific process, helping ensure that long-horizon autonomous discovery remains grounded in traceable evidence.

### Knowledge State Representation

The Knowledge State is the persistent representation of an ongoing Pinocchio investigation. Rather than preserving the model transcript as research memory, Pinocchio maintains a canonical JSON snapshot that is carried across agent sessions. The snapshot organizes accumulated scientific records into typed top-level collections, including hypotheses, findings, literature records, critic reviews, identified gaps, and repair tasks. Each entity stores its own scientific content, lifecycle state, and references to related entities.

Relations are encoded as typed references within entity records, linking findings, hypotheses, literature, critiques, and other research objects while preserving provenance. Explicit provenance-aware representations provide a foundation for tracing the origins and derivation of scientific information ^18,19^.

Different entity types have distinct lifecycle states. For example, a hypothesis may transition from pending to testing and later become supported, partially supported, or rejected as evidence accumulates. Findings and repair tasks maintain separate state semantics for validation and corrective work, respectively. These states evolve independently, allowing changes to one part of the research record without implicitly altering related entities.

Critical review is preserved explicitly in the Knowledge State. Each critique is linked to the finding it evaluates, while the corresponding issue is also represented in the critic reviews and identified gaps collections. Actionable gaps may give rise to independent repair tasks that record the target entity, affected files, and repair status. A reject decision can downgrade a finding to preliminary status. Completing a repair task addresses the identified issue but does not by itself restore the finding to confirmed status; the finding must first be re-evaluated in a subsequent research iteration. Revalidation therefore remains a separate scientific operation rather than a side effect of task completion.

This representation treats scientific discovery as the evolution of an epistemic state in which claims remain provisional, evidence remains traceable, and criticism and revision remain part of the scientific record. In this sense, the Knowledge State operationalizes a central feature of research: knowledge advances through iterative hypothesis formation, evidential evaluation, critique, and correction.

### Autonomous Scientific Discovery

Pinocchio conducts research as a sequence of state-conditioned iterations over the persistent Knowledge State. At the beginning of each iteration, the Orchestrator constructs a model context from the research question and the current research state, including a compact Knowledge State summary, critic feedback, the repair queue, and human feedback when available. The research agent uses this context to decide what to investigate next.

The Orchestrator defines the capability boundary for each iteration by configuring the available Model Context Protocol (MCP) servers and tool allowlist, while the research agent selects individual tool calls within that boundary. Skills are exposed through a discovery interface, and the agent loads workflow or scientific skills as they become relevant, without placing the entire skill library in context.

Throughout execution, the agent registers computational artifacts and uses the Knowledge State interface to add or revise hypotheses, findings, literature links, and other research records, preserving intermediate scientific products together with their provenance.

At the end of each iteration, newly added findings are submitted to the critic for evaluation based on their evidence, statistics, and interpretation. The critic identifies findings that require review and returns structured accept, revise, or reject judgments with the corresponding issues. These outcomes are incorporated into the Knowledge State, where they may generate research gaps and, when actionable, repair tasks, so that critic feedback conditions subsequent iterations rather than remaining only in the model transcript.

The Orchestrator then determines whether another iteration is required, subject to a configurable maximum number of iterations. If research continues, a new model session is initialized from the updated Knowledge State; otherwise, Pinocchio enters report generation, in which the report writer agent rereads the final Knowledge State and its provenance records as the primary scientific record.

### Benchmarks

**PaperBench** ^20^ assesses an agent’s ability to interpret scientific papers and implement the research procedures they describe. It contains 20 ICML 2024 Spotlight and Oral papers covering diverse research problems, methods, and experimental workflows. Each paper is paired with a hierarchical evaluation rubric co-developed with an original author, in which the replication objective is decomposed into weighted criteria at increasing levels of granularity. We used the Code-Dev setting, which assesses whether the agent translates the described research procedures into an executable research codebase. Each leaf criterion receives a binary score, and leaf scores are aggregated through the rubric weights into an overall score between 0 and 1. Internet access was permitted. Each agent received the paper-specific blacklist, which lists the original authors’ repositories and other online replications, and was instructed not to access these resources.

**BixBench-Verified-50** ^21^ is a curated subset of BixBench ^22^ containing 50 questions across 33 data capsules of real biological data, with clarified question wording and corrected reference answers. For each question, the agent explores the associated data, performs a multistep analysis, and reports a final answer. Answers are graded by exact string matching (17 questions), numerical range matching (13 questions), or an LLM verifier (20 questions). We report accuracy, the proportion of all questions answered correctly.

**HeurekaBench** ^23^ builds open-ended research questions from published studies for evaluating agents as AI co-scientists. Its single-cell biology instantiation, sc-HeurekaBench, poses open-ended research questions on single-cell RNA sequencing data from 13 recent studies of human and mouse tissues, spanning development, aging, infection, cancer, and neurodegenerative disease. We used sc-HeurekaBench-Lite, the benchmark authors’ subset of questions on datasets. Each question is derived from an insight whose reported findings were reproduced by executing the study’s analysis code on the published data, yielding 22 open-ended questions (OEQs) and 18 multiple-choice questions (MCQs). For each OEQ, the agent designs and executes its own analysis and reports a conclusion, which an LLM judge scores for correctness on a 1 to 5 scale. The judge decomposes both the response and the reference answer into atomic facts and gives full credit only to facts supported by dataset-derived evidence. For each MCQ, the agent selects its answers, and responses are scored by accuracy, precision, and recall against the reference options. Each agent received a blacklist of the source publications and their code repositories and was instructed not to access these resources. The three benchmarks target complementary stages of research. PaperBench evaluates the implementation of research procedures described in the literature, BixBench-Verified-50 evaluates multistep analysis of biological data toward a verifiable answer, and HeurekaBench evaluates open-ended discovery from experimental data. All LLM-based grading used Claude Sonnet 4.5 as the judge model, including the PaperBench rubric grading, the BixBench-Verified-50 LLM verifier, and the HeurekaBench OEQ scoring.

### Experimental Setup

We evaluated two agent harnesses with two underlying language models, with each benchmark addressing a distinct question. PaperBench, whose hierarchical rubric allows score differences to be decomposed by research-workflow category, was used to assess consistency across backbone models. On this benchmark, each harness was evaluated with Claude Sonnet 4.5^24^ and GLM-5.2^25^, resulting in four configurations: Claude Code with Claude Sonnet 4.5, Claude Code with GLM-5.2, Pinocchio with Claude Sonnet 4.5, and Pinocchio with GLM-5.2. Because consistency across backbone models was assessed on PaperBench, and to limit the computational cost of long-horizon rollouts, BixBench-Verified-50 and HeurekaBench were only evaluated with Claude Sonnet 4.5.

The Claude Code baseline used the vanilla Claude Code CLI engine ^26^ with the task prompt and benchmark files. Both harnesses retained the standard Claude Code tools, including file reading, editing, and shell execution. For Pinocchio, the same skill library and MCP tool configuration were used for all tasks across the three benchmarks. The library was fixed before evaluation and contained no task-specific skills for any benchmark task. Thirteen MCP tools were available to the research agent for code execution, literature retrieval, document access, Knowledge State operations, hypothesis management, artifact storage, and repair-task management.

All configurations were evaluated in the same base execution environment and received identical task materials. Each rollout was subject to the same wall-clock limit of 3600 seconds, with a maximum output length of 36,000 tokens per model call. Pinocchio was configured with a maximum of three research iterations.

### Statistical analysis

To identify the sources of the PaperBench gains, we mapped the graded rubric leaves to seven research-workflow categories and calculated each category’s weighted contribution to the overall score difference between Pinocchio and Claude Code, defined as the category’s share of total rubric weight multiplied by the within-category weighted score difference (Figure 2). Cross-model consistency of the within-category differences was assessed with Pearson correlation (Supplementary Figure S1).

**Figure 2.**
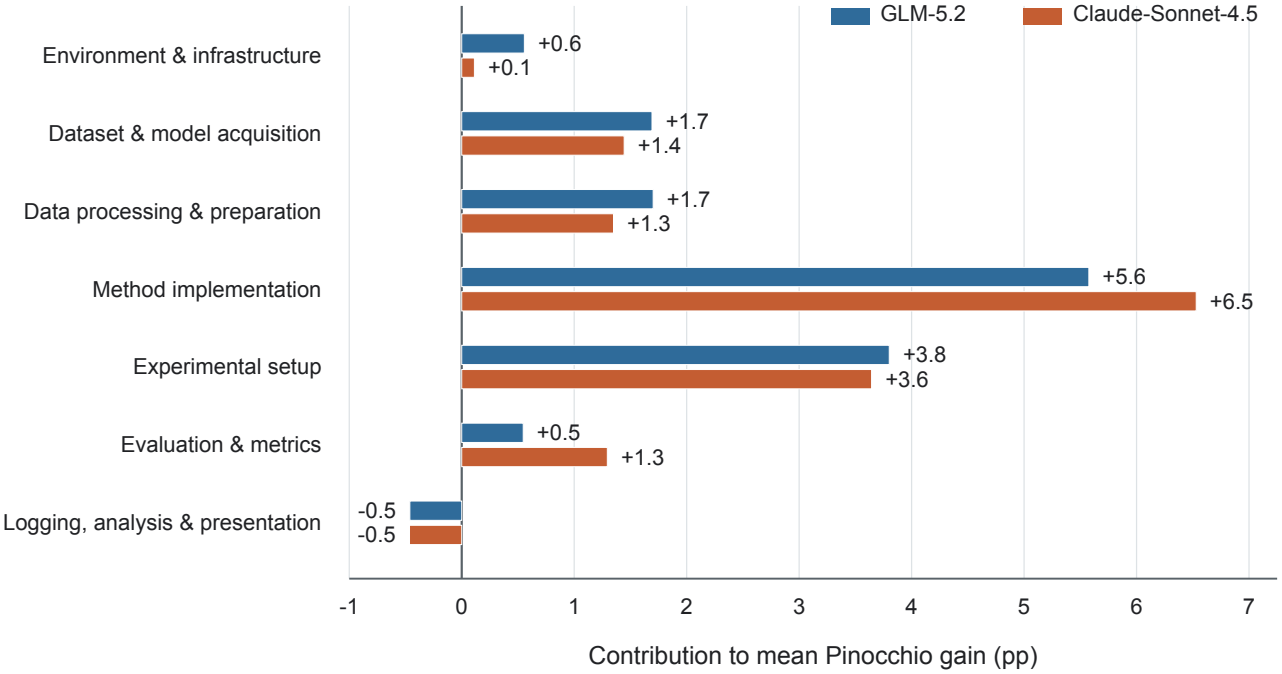
Rubric-category weighted contributions to the overall Pinocchio score difference. Bars show the weighted contribution of each PaperBench rubric category to the mean score difference. Contributions are expressed in percentage points (pp). Positive values indicate categories in which Pinocchio increased the overall score, whereas negative values indicate a decrease. **Alt text:** Horizontal grouped bar chart of seven PaperBench rubric categories, with bars for GLM-5.2 and Claude Sonnet 4.5. Values in percentage points (GLM-5.2, Claude Sonnet 4.5): environment and infrastructure 0.6, 0.1; dataset and model acquisition 1.7, 1.4; data processing and preparation 1.7, 1.3; method implementation 5.6, 6.5; experimental setup 3.8, 3.6; evaluation and metrics 0.5, 1.3; logging, analysis and presentation negative 0.5 for both. Method implementation and experimental setup contribute most for both models.

To assess whether analyses were appropriate for the experimental design of each dataset, we conducted an exploratory rigor evaluation of the responses to the 22 HeurekaBench OEQs. For each question, we wrote a criteria note from the dataset metadata, specifying the independent unit of analysis, the number of units per group, whether the conditions named in the question were present in the data, and which statistics could only be descriptive. An LLM judge rated each response on six criteria (Table 3(B)), classifying it as “Pass,” “Fail,” or “Not Applicable,” and citing the relevant source. Additionally, an overall rigor score ranging from 1 to 5 was assigned. Pass rates excluded not-applicable ratings.

### Computational Resource Use and Carbon Footprint

To improve computational transparency, we estimated the operational carbon footprint of a representative Pinocchio run using the Green Algorithms framework ^27^. A 40-minute run on eight NVIDIA H100 SXM5 GPUs (700 W maximum TDP each ^28^) with 1,024 GB of memory (0.3725 W/GB ^27^) consumed an estimated 3.99 kWh of IT energy, or 6.06 kWh after applying an industry-average PUE of 1.52^29^. At the EPA eGRID 2023 SERC Midwest (SRMW) emission rate of 0.566 kg CO_2_e/kWh ^30^, this corresponds to 3.43 kg CO_2_e per run, or 2.30 kg CO_2_e under the Azure East US 2 (Virginia) grid factor of 0.379 kg CO_2_e/kWh ^31,32^.

## RESULTS

### PaperBench

Pinocchio achieved higher overall scores than Claude Code with both backbone models (Table 1). The overall score increased from 0.4247 to 0.5638 with Claude Sonnet 4.5 (+0.1391) and from 0.7033 to 0.8375 with GLM-5.2 (+0.1342). This improvement was broadly distributed across the benchmark (Supplementary Table S1). With Claude Sonnet 4.5, Pinocchio achieved a higher score on 15 of the 20 papers; with GLM-5.2, it improved performance on 18 of the 20 papers.

**Table 1.** Performance on PaperBench across four configurations.

| Model | Overall Score |
|---|---|
| Claude Code (Sonnet 4.5) | 0.4247 |
| Pinocchio (Sonnet 4.5) | **0.5638** |
| Claude Code (GLM-5.2) | 0.7033 |
| Pinocchio (GLM-5.2) | **0.8375** |

Decomposition of the score differences across the seven rubric categories showed the largest contributions from method implementation and experimental setup, which together accounted for approximately 70% of the overall improvement under both models (Figure 2). Positive contributions were also observed in dataset and model acquisition, data processing and preparation, and evaluation and metrics, whereas logging, analysis, and presentation showed a small negative contribution under both models. Within-category score differences (see Supplementary Figure S1) were correlated across the two backbones (Pearson *r* = 0.775, *p* = 0.041, *n* = 7), and per-paper score differences were not (*r* = −0.021, *p* = .930, *n* = 20). The papers that benefited most from Pinocchio differed between the two backbones, and the pattern of gains across research-workflow categories was more consistent.

### BixBench-Verified-50

Table 2 shows the results on BixBench-Verified-50. Pinocchio answered 43 of the 50 questions correctly, corresponding to an accuracy of 86.0%, and Claude Code answered 39 questions correctly (78.0%). Review of the incorrect answers showed that most of Claude Code’s errors arose from misreading the question or mishandling the data, including applying an additional filter, inverting the direction of a ratio, and grouping files incorrectly. Pinocchio trajectory showed the critic flagging the corresponding issue and the analysis being revised in a subsequent iteration.

**Table 2.** Performance on BixBench-Verified-50.

| Configuration | Answered | Correct | Accuracy (%) |
|---|---|---|---|
| Claude Code | 50 | 39 | 78.0 |
| Pinocchio | 50 | 43 | **86.0** |

**Table 3.** Performance and analytical rigor on sc-HeurekaBench-Lite with Claude Sonnet 4.5. (A) Benchmark metrics on 22 OEQs and 18 MCQs; MCQ accuracy requires an exact match with the correct option set, and recall and precision are computed over options. (B) Exploratory rigor evaluation of the same OEQ responses.

| *(A) Benchmark metrics* |  |  |  |  |  |  |  |
|  | **OEQs** | **MCQs** |  |  |  |  |  |
| **Configuration** | Correctness [1–5] | Accuracy [%] | Recall [%] | Precision [%] |  |  |  |
|---|---|---|---|---|---|---|---|
| Claude Code | **3.45** | 55.6 | 78 | 74 |  |  |  |
| Pinocchio | 3.14 | **61.1** | **89** | **81** |  |  |  |
| *(B) Analytical rigor of OEQ responses* |  |  |  |  |  |  |  |
| **Configuration** | Statistical unit [%] | Inference vs. sample size [%] | Grouping faithful [%] | Uncertainty reported [%] | Causal language avoided [%] | Conclusions supported [%] | Overall rigor [1–5] |
| Claude Code | 29 | 6 | 91 | 14 | 82 | 73 | 2.23 |
| Pinocchio | **100** | **89** | **95** | **100** | **100** | **95** | **4.68** |

### HeurekaBench

Table 3(A) shows the benchmark results on sc-HeurekaBench-Lite. On the 22 OEQs, Claude Code obtained a mean correctness score of 3.45 and Pinocchio obtained 3.14. On the 18 MCQs, Pinocchio answered 11 questions correctly (61.1%) and Claude Code answered 10 (55.6%), with option-level recall of 89% and 78% and precision of 81% and 74%, respectively. To examine the lower OEQ score of Pinocchio, we evaluated the analytical rigor of the same OEQ responses.

Table 3(B) shows the results of the rigor evaluation. Pinocchio received a mean overall rigor score of 4.68 and Claude Code received 2.23. The largest differences were in the use of an appropriate statistical unit (100% vs 29%), inference commensurate with sample size (89% vs 6%), and reporting of uncertainty (100% vs 14%). Claude Code responses that did not pass the statistical-unit check treated individual cells as independent samples in group comparisons and often reported very small *p* values. Rigor scores were negatively correlated with correctness scores for Pinocchio.

The two Claude Code responses that failed the grouping check addressed the two questions on the small-intestine dataset, which asked about Cdx1 knockout and dietary groups; neither condition was present in the provided data. However, Claude Code treated the intestinal stem cell samples as the knockout group, reported 6,576 differentially expressed genes from this grouping, and received a correctness score of 4. Pinocchio reported that the data did not contain the requested conditions, noted that the cells were derived from tissue and not from organoids, and received a score of 1. These two questions accounted for 0.27 of the 0.31 points separating the two configurations in mean OEQ correctness.

## DISCUSSION

The results suggest that the organization of the research workflow contributes to agent performance independently of the underlying model. On PaperBench, both backbone models showed similar patterns of improvement across research-workflow activities (Figure 2). This pattern suggests that persistent Knowledge State helps agents coordinate and complete interdependent research procedures. Therefore, Pinocchio’s benefits appear systematic, associated with common research-workflow activities, and not confined to one model or a few specific tasks. A slight decrease was observed in logging, analysis & presentation, potentially because Pinocchio primarily focuses on maintaining the Knowledge State, preserving provenance, and supporting research continuity rather than presentation-oriented tasks. Additionally, Pinocchio’s Report Writer may support some of these tasks. However, it was not used in this evaluation because PaperBench evaluates code repositories, not research reports.

These findings are consistent with our design goal of Pinocchio: users can plug in different backbone models, whether open-source or proprietary, and obtain consistent improvements in scientific discovery capability from the same underlying harness support.

Pinocchio’s lower OEQ correctness (Table 3(A)) on HeurekaBench stems from its more rigorous approach to drawing conclusions. OEQ correctness measures agreement with the conclusions of the source publication ^23^, and the difference between the two configurations lay mainly in the quality of the analysis behind each conclusion. The benchmark rubric assigns the lowest score to responses stating that the data cannot answer the question ^23^. Pinocchio was therefore penalized on the two small-intestine questions for reporting that the requested groups were absent; these two questions accounted for 0.27 of the 0.31 point gap.

Pinocchio also did not invent experimental designs that the data could not support. The clearest difference was the unit of statistical inference. Pinocchio used an appropriate statistical unit in all applicable responses and Claude Code in 29%, with the remaining Claude Code responses treating individual cells as independent samples. On the neuromuscular junction question, Claude Code applied a chi-square test to individual cells and reported a 4.19-fold increase with *p* = 10^−109^; the data contained 13 donors, and a donor-level test gives *p* ≈ 0.035. On the ovarian endothelial question, Claude Code reported 2,276 differentially expressed genes from 798 cells, and a donor-level comparison of four versus four animals yields fewer than ten. Treating cells as independent samples is a form of pseudoreplication that inflates the effective sample size and is a recognized source of false discoveries in single-cell differential expression analysis ^33,34^. Claude Code arrived at the correct conclusion despite an unsound analysis, suggesting that its higher score did not necessarily reflect sound reasoning. However, its reported significance was inflated and could not be relied upon. When donor-level tests were not significant, Pinocchio’s responses diverged from the published finding and lost score, but its statistics remained valid as reported. For biomedical research, an agent that reports the limits of the data provides a sounder basis for follow-up work than one that constructs a design to reach an expected result.

These findings relate to two lines of previous work. The HeurekaBench results are consistent with recent work on evaluating biomedical research agents. BiomniBench argued that outcome-only scoring rewards reaching the expected answer, cannot distinguish a sound analysis from a flawed one, and penalizes defensible analyses that diverge from the reference; in its process-level evaluation, agents scored lowest on method selection, and the agent harness shifted scores by more than successive model generations ^35^. Audits of agent benchmarks have found that many apparent agent failures arise from the benchmark itself, including broken specifications and implicit assumptions ^36^, and the HeurekaBench authors note that their evaluation relies only on the final response and could be strengthened by verifying intermediate workflow steps ^23^. The design of Pinocchio relates to previous work on feedback and memory in language agents. MemGPT manages information across memory tiers to support interaction beyond a single context window ^37^. Reflexion stores verbal reflections in an episodic memory to inform subsequent attempts ^13^, and CRITIC uses feedback from external tools to guide verification and revision ^14^. In scientific research, Agent Laboratory organizes literature review, experimentation, and report writing within an agent-based workflow ^5^. Pinocchio emphasizes the persistent representation of the investigation itself: hypotheses, findings, evidence links, critiques, and repair tasks remain explicit research objects across sessions. Groth et al. ^38^ provide an early precedent for claim-level representation by organizing individual scientific statements together with their associated context. This provides a concrete way to connect iterative agent execution with the evolving scientific record.

### Limitations

This study has several limitations. First, most BixBench-Verified-50 questions can be completed with a single tool call, so the benchmark has limited capacity to reflect the long-horizon capabilities that Pinocchio targets, and the difference between Pinocchio and baseline may reflect run-to-run variability. Second, the runtime and API cost of Pinocchio were approximately three times those of Claude Code because of the additional model calls required to maintain the Knowledge State. Finally, existing benchmarks for AI scientists mostly score the final answer against a reference and may contain defects that appear as agent failures ^35,36^. We plan to construct a benchmark of long-horizon biomedical investigations that also evaluates the validity of the analysis, and to use it to further evaluate Pinocchio.

## CONCLUSION

Pinocchio provides an agent harness for autonomous scientific discovery by organizing long-horizon research around a persistent, provenance-aware representation of the evolving research state. Across two underlying language models, this architecture improved performance across diverse scientific workflows, with consistent gains in core activities including method implementation and experimental setup. Its conclusions also remained faithful to the data: in open-ended analysis of single-cell data, Pinocchio reported when the requested conditions were absent and used the appropriate unit of statistical inference. By preserving hypotheses, findings, evidence, critiques, and unresolved problems as explicit research objects that guide subsequent investigation, Pinocchio shifts AI scientist systems from transcript-centric agent architectures toward stateful, iterative, and reliable scientific reasoning grounded in an explicit representation of the evolving scientific record. This approach offers a practical foundation for biomedical informatics systems that must coordinate complex analyses, maintain traceability across research steps, and support reproducible scientific investigation.

## AUTHOR CONTRIBUTIONS

Shengxin Hong (Conceptualization, Methodology, Software, Investigation, Formal analysis, Visualization, Writing – original draft, Writing – review & editing). Grace Cooper (Investigation, Validation, Writing – review & editing). Ethan Hillis (Software, Investigation, Writing – review & editing). Inez Oh (Formal analysis, Validation, Writing – review & editing). Albert M. Lai (Conceptualization, Resources, Supervision, Funding acquisition, Writing – review & editing). Zachary Abrams (Conceptualization, Methodology, Software, Investigation, Formal analysis, Visualization, Supervision, Project administration, Funding acquisition, Writing – review & editing).

## CONFLICTS OF INTEREST

None declared.

## FUNDING

This research was funded and supported by the ALS Finding a Cure Foundation, the Hop On A Cure Foundation and the ALS Network.

## DATA AVAILABILITY

The source code for Pinocchio is available at https://github.com/ShengxinHong/Pinocchio. PaperBench, BixBench, and HeurekaBench are publicly available from their original sources ^20,21,23^. Agent trajectories and grading outputs generated in this study are available from the corresponding author upon reasonable request.

## Notes

https://github.com/ShengxinHong/Pinocchio

### Competing Interest Statement

The authors have declared no competing interest.

### Summary of Updates

This update corrects several typos in the article.

