## Supplementary Materials for "Pinocchio: A Stateful Agentic System for Long-Horizon Autonomous Scientific Discovery"

**Table S1.** Per-paper scores across agent configurations. Bold scores indicate the higher score between the baseline and Pinocchio for each paper within each underlying language model.

| Paper | Claude Sonnet 4.5 | Pinocchio (Sonnet) | GLM-5.2 | Pinocchio (GLM) |
| --- | --- | --- | --- | --- |
| stochastic-interpolants | 0.629 | **0.895** | 0.762 | **0.992** |
| bam | **0.817** | 0.539 | 0.922 | **0.944** |
| lca-on-the-line | **0.484** | 0.464 | 0.692 | **0.784** |
| bbox | 0.332 | **0.400** | 0.382 | **0.687** |
| mechanistic-understanding | **0.747** | 0.655 | 0.953 | **0.967** |
| ftrl | **0.415** | 0.408 | 0.584 | **0.676** |
| sapg | **0.343** | 0.340 | 0.764 | **0.973** |
| sequential-neural-score-estimation | 0.658 | **0.809** | 0.656 | **0.965** |
| sample-specific-masks | 0.488 | **0.761** | 0.871 | **0.912** |
| all-in-one | 0.491 | **0.632** | 0.778 | **0.912** |
| bridging-data-gaps | 0.253 | **0.389** | 0.559 | **0.765** |
| adaptive-pruning | 0.196 | **0.453** | 0.473 | **0.599** |
| rice | 0.309 | **0.497** | 0.600 | **0.887** |
| what-will-my-model-forget | 0.414 | **0.445** | 0.552 | **0.894** |
| test-time-model-adaptation | 0.239 | **0.540** | 0.677 | **0.874** |
| lbcs | 0.441 | **0.745** | 0.937 | **0.942** |
| robust-clip | 0.161 | **0.390** | **0.705** | 0.673 |
| fre | 0.435 | **0.619** | 0.508 | **0.643** |
| stay-on-topic-with-classifier-free-guidance | 0.252 | **0.777** | 0.868 | **0.912** |
| pinn | 0.387 | **0.515** | **0.826** | 0.749 |

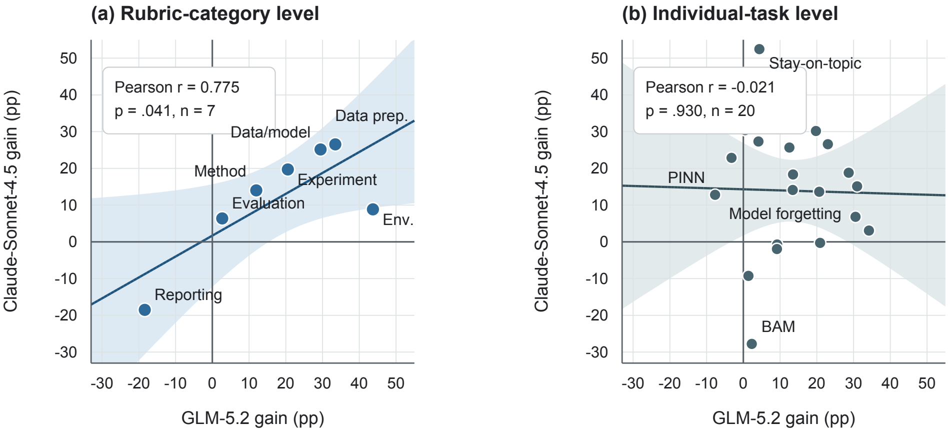


**Figure S1.** Cross-model consistency of Pinocchio score differences. (a) Relationship between the within-category score differences across the seven PaperBench rubric categories. Each point represents one rubric category. (b) Corresponding relationship between per-paper score differences across the 20 individual benchmark papers, with each point representing one paper. Lines show the linear fit, with shaded areas representing the 95% confidence interval. Pearson correlation coefficients, two-sided $p$ values, and sample sizes are shown in each panel.
